# Degeneratigs: Shortest Text Representations of *k*-mers using Degenerate Strings

**DOI:** 10.64898/2026.12.23.776349

**Authors:** Leonard Bohnenkämper, Andreas Rempel, Jens Stoye, Luca Parmigiani

## Abstract

A *k*-mer is a string of length *k*. Given a set of *k*-mers, a natural compression problem is to represent the set compactly using a set of strings whose substrings of length *k* are exactly the input set. This problem is particularly relevant in genomics, where large collections of *k*-mers are used to represent genomes. Several previous works have considered variations of this problem, including eulertigs and matchtigs, which aim to find a set of strings with the smallest cumulative length that exactly represent the original *k*-mer set. We generalize these approaches by using *degenerate strings*. Unlike ordinary strings, each position in a degenerate string can be associated with more than one character. This allows us to compactly represent small variations in the original *k*-mer set, such as single nucleotide variants in genomic sequences.

We focus on a specific class of degenerate strings, also known as 1-degenerate or indeterminate strings, where each position represents a non-empty subset of the alphabet. We formalize this concept by defining *degeneratigs* as a set of degenerate strings that exactly covers a given set of *k*-mers with minimum total length. We then prove that finding such a set is NP-hard in general, for both fixed *k* ≥ 3 and for fixed alphabet size |*Σ*| ≥ 4, via a reduction from the vertex cover problem. Moreover we give exact and heuristic algorithms based on integer linear programming and evaluate degeneratigs on real genomic data.

## 1 Introduction

Substrings of length *k*, known as *k*-mers, are a fundamental abstraction in computational biology. They are used for indexing and querying large sequence collections [8], estimating sequence similarity [10], metagenomic classification [15], read correction [9], genome assembly [4], and the construction of de Bruijn graph representations of genomes and pangenomes [7].

The growing use of *k*-mer-based representations makes their storage an important problem. Many compressed data structures store *k*-mers compactly, but they are not always directly usable as sequence text. Often, the represented *k*-mers must be queried, or decompressed, before they can be used by tools that expect ordinary strings. However, when the downstream task depends only on the set of represented *k*-mers, it is not necessary to store the original sequences. It is sufficient to store any collection of strings whose substrings of length *k* form the desired *k*-mer set.

A classical representation is given by the unitigs of the compacted de Bruijn graph. In the edge-centric view, a de Bruijn graph represents each input *k*-mer with an edge between its length-(*k* − 1) prefix and its length-(*k* − 1) suffix. *Unitigs* are the strings spelled by maximal non-branching paths in such graph. When only the represented *k*-mer set matters, the graph topology is unnecessary, and shorter textual representations may be possible.

Early work on this problem considered exact plain-text representations in which each input *k*-mer is represented exactly once. Břinda *et al*. [5], and independently Rahman and Medvedev [11], formulated this problem and proposed greedy heuristics for computing such representations. The former authors introduced the problem under the name *simplitigs* and gave a greedy algorithm for computing them, implemented in the tool ProphAsm. The latter authors introduced the equivalent notion of *spectrum-preserving string sets* (SPSSs) and proposed the UST algorithm. The term SPSS is now standard for the broader definition in which input *k*-mers can be repeated, and we use the term in this sense throughout the paper.

Schmidt and Alanko [12] later showed that a minimum representation can be computed in time linear in the size of the *k*-mer set. Their algorithm “Eulerises” the de Bruijn graph by adding arcs, computes an Eulerian cycle, and then breaks this cycle at the added arcs. The resulting optimal strings are called *eulertigs*. Schmidt *et al*. [13] considered a more general model in which input *k*-mers may be repeated. They proposed a polynomial-time algorithm using matching: possible joins are represented by min-cost paths between imbalanced degree nodes. Minimum representations in this model are called *matchtigs*. A related relaxation is given by *masked superstrings* [14], which allows more compaction in the text by introducing *k*-mers not present in the input set, and then using a bit-vector to recover the original set.

However, all these representations are still ordinary strings. They reduce redundancy caused by overlaps between *k*-mers, but they cannot merge local alternatives into a single position. Degenerate strings provide a natural way to represent such variation: each position may contain a non-empty set of possible characters rather than a single character.

In this work, we introduce the problem of representing a set of *k*-mers by degenerate strings. We call such representations *degeneratigs*. As for ordinary SPSSs, the representation must be exact: the set of *k*-mers spelled by the degeneratigs must be exactly the input set. We show that finding a minimum-length set of degeneratigs is NP-hard, even when the alphabet size is fixed to four. This holds when the same *k*-mer may appear more than once, and also in the repeat-free case. Finally, we give integer linear programming formulations for the two variants of the problem and evaluate degeneratigs on a SARS-CoV-2 genomes dataset.

## 2 Preliminaries

Let *s* ∈ *Σ*^*^ be a *string* over a finite alphabet *Σ*, and let *s*[*i, j*] denote the substring of *s* that starts at index *i* and ends at index *j*. The character at position *i* is denoted *s*[*i*]. A string *p* is a *prefix* of *s* and *t* is a *suffix* of *s* if *s* = *pt*, where *p* and *t* can be empty strings. The length of a string is denoted by |*s*|.

A *k*-mer *x* ∈ *Σ*^*k*^ is a string of length *k* ≥ 1. The *k*-*spectrum* of a string *s*, denoted S_*k*_(*s*), is the set of all distinct *k*-mers present as a substring in *s*. The *k*-spectrum of a set of strings *S* is the union of the *k*-spectra of all strings in *S, S*_*k*_(*S*) = ⋃_*s∈S*_ *S*_*k*_(*s*). For a *k*-mer *x* ∈ *Σ*^*k*^, let occ_*s*_(*x*) denote the number of occurrences of *x* as a substring in *s*. Given a set of strings *S*, occ_*S*_(*x*) denotes the total number of occurrences of *x* in *S*, occ_*S*_(*x*) = ∑_*s∈S*_ occ_*s*_(*x*).

A *degenerate string* over alphabet *Σ* is a sequence of non-empty subsets of *Σ*, i.e., *d* = *d*_1_ … *d*_*ℓ*_, where *d*_*i*_ ⊆ *Σ, d*_*i*_≠ ∅. In the literature, this type of string is also referred to as *1-degenerate string* or *indeterminate string*, in contrast to *k-degenerate strings*, where each position in the sequence is a set of strings of length *k* [2]. For simplicity, we will refer to 1-degenerate strings simply as degenerate strings throughout this work. Other variants also exist, such as *generalized degenerate strings*, where the string length between sets can vary, and *elastic degenerate strings*, where a set may contain strings of different lengths, including the empty string. For more details, see [3].

Let *ϕ*(*d*) be the set of ordinary strings *induced* by a degenerate string *d*, obtained by choosing a single character from each subset. For example, let *d* = GA{A, G}GT{A, G, T}, where singleton sets are written without braces. Then, *ϕ*(*d*) = {GAAGTA, GAAGTG, GAAGTT, GAGGTA, GAGGTG, GAGGTT}. The length of a degenerate string, denoted |*d*|, is the total number of positions. Each position, represented as a set of characters, is counted as one, regardless of how many characters it contains. In the example above, |*d*| = 6. The *k*-spectrum of a degenerate string *d* is the set of *k*-mers of *ϕ*(*d*), so *S*_*k*_(*d*) = *S*_*k*_(*ϕ*(*d*)), and similarly for a set of degenerate strings *D*, S_*k*_(*D*) = ⋃_*d∈D*_ *S*_*k*_(*ϕ*(*d*)). For a set of degenerate strings *D* and a *k*-mer *x* ∈ *Σ*^*k*^, we define occ_*D*_(*x*) as the number of length-*k* windows, over all degenerate strings in *D*, that induce *x*.

Lastly, to indicate an arbitrary non-empty subset of *Σ* appearing in a degenerate string, we sometimes use the character *.

## 3 Representing *k*-mers as Text

A set of *k*-mers can be represented compactly by one or more strings whose *k*-spectrum is exactly the input set. This becomes especially important given the scale of genomic data, where representing all *k*-mers of a large set of genomes in a compact plain text format can be significantly more space-efficient [5, 13].

Given a set of *k*-mers *K* ⊆ *Σ*^*k*^, a *spectrum-preserving string set* (SPSS) for *K* is a set of strings *S* such that S_*k*_(*S*) = *K*. The cumulative length of *S* is *CL*(*S*) = Σ_*s∈S*_ |*s*|. There are two well-studied variants, depending on whether repeated occurrences of a *k*-mer are allowed or not.

### Problem 1

(Eulertigs). Given a set *K* ⊆ *Σ*^*k*^, find an SPSS *S* for *K* of minimum cumulative length such that occ_*S*_(*x*) = 1 for every *x* ∈ *K*.

The strings in an optimal solution are called *eulertigs* and a possible solution can be computed in time linear in the input size [12]. Schmidt *et al*. [13] proposed a generalization of Problem 1 where repetitions of *k*-mers are allowed.

### Problem 2

(Matchtigs). Given a set *K* ⊆ *Σ*^*k*^, find an SPSS *S* for *K* of minimum cumulative length.

The only requirement is that no *k*-mer outside *K* occurs. The strings in an optimal solution are called *matchtigs*, and such a solution can be computed in polynomial time [13]. Since every solution of Eulertigs is also feasible for Matchtigs, the optimal cumulative length of matchtigs is at most that of eulertigs. Repeating a *k*-mer can be useful since it may avoid the additional *k* − 1 characters to start a new string. We now propose new variants of Problems 1 and 2 for degenerate strings. We define a *spectrum-preserving degenerate string set* (SPDS) for *K* as a set of degenerate strings *D* such that *S*_*k*_(*D*) = *K*, and let the cumulative length of *D* be *CL*(*D*) = Σ_*d∈D*_ |*d*|.

### Problem 3

( Degeneratigs). Given a set *K* ⊆ *Σ*^*k*^, find an SPDS *D* for *K* of minimum cumulative length.

In Degeneratigs, repetitions are allowed: a *k*-mer in *K* may be induced by more than one length-*k* window in the degenerate strings. The only requirement is that no *k*-mer outside *K* is induced. We also give a repeat-free variant, where we count how often *k*-mers in *K* are induced by degenerate windows.

### Problem 4

( Repeat-Free Degeneratigs). Given a set *K* ⊆ *Σ*^*k*^, find an SPDS *D* for *K* of minimum cumulative length such that occ_*D*_(*x*) = 1 for every *x* ∈ *K*.

## 4 Degeneratigs is NP-hard

In this section, we prove that Problem 3 and Problem 4 are both NP-hard. For both fixed *k* and fixed |*Σ*| the number of distinct *k*-mers is finite. As a result, a brute-force algorithm that exhaustively tests all possible combinations would run in (nominally) constant time, albeit very slow in practice. The problem for both fixed *k* and |*Σ*| is thus trivially not NP-hard. Our proofs thus rely on *k* or |*Σ*| being unbounded.

We provide two reductions from Minimum Vertex Cover, one for the case of fixed *k* ≥ 3 and unbounded alphabet size, and another for fixed alphabet size |*Σ*| ≥ 4 and unbounded *k*. Finally, we give a separate reduction from Minimum Disjunctive Normal Form for the binary alphabet, which applies only to Problem 3.

We use the natural decision versions of these optimization problems, where the input additionally contains a length bound *L*, and the question is whether there exists a feasible representation of cumulative length at most *L*.

### 4.1 A Reduction for Fixed *k*

To prove NP-hardness of finding a degenerate string set of minimum cumulative length, we construct a reduction from a well-known combinatorial problem: Minimum Vertex Cover. A *vertex cover* in an undirected graph *H* is a set *C* of vertices such that every edge of *H* is incident to at least one vertex in *C*. The minimum size of a vertex cover in *H* is denoted by *τ* (*H*). Minimum Vertex Cover is the following minimization problem: given a graph *H*, find a vertex cover of *H* of size *τ* (*H*).

Let *H* = (*V, E*) be a simple graph and let *k* ≥ 3. We present how to build from *H* a set of *k*-mers *K*_*H*_ over an alphabet of size 3|*V* | + |*E*|, for *k* = 3, and an alphabet of size 3|*V* | + |*E*| + 1, for *k >* 3. The set of *k*-mers *K*_*H*_ is constructed to guarantee that *H* has a vertex cover of size at most *r* if and only if there exists an SPDS of cumulative length at most *k*|*V* | + *k*|*E*| + *kr* + (|*V* | − *r*).

We first describe it for *k* = 3 and then show how to generalize it for *k >* 3. For convenience, we do not write 3 in each formula but we write *k*, so that the same formulas apply later when we generalize. Let *v*_1_, …, *v*_|*V* |_ denote the vertices in *V* and *e*_1_, …, *e*_|*E*|_ the edges in *E*. The set *K*_*H*_ will be the union of the following sets of *k*-mers. For each vertex *v*_*i*_ we introduce three unique characters 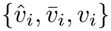 and two overlapping *k*-mers:

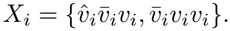

Let *X* = *X*_1_ ∪ *X*_2_ ∪ … ∪ *X*_|*V* |_. For each edge *e*_*j*_ = (*v*_*p*_, *v*_*q*_) ∈ *E* introduce one unique character *e*_*j*_ and three non-overlapping *k*-mers:

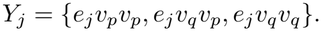

Since edges are undirected, either *e*_*j*_*v*_*q*_*v*_*p*_ or *e*_*j*_*v*_*p*_*v*_*q*_ is a valid option for the middle *k*-mer. Let *Y* = *Y*_1_ ∪ *Y*_2_ ∪ … ∪ *Y*_|*E*|_, then *K*_*H*_ = *X* ∪ *Y*. We refer to the process of combining two *k*-mers in a single degenerate *k*-mer as *merging*. We say that a vertex *v*_*i*_ is *selected* if at least two distinct *k*-mers of the form \**v*_*i*_*v*_*i*_ are merged together.

Let 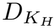 be a spectrum-preserving degenerate string set for the set of *k*-mers *K*_*H*_, constructed from a graph *H* via our reduction. We define a bipartition of the strings in 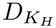 as follows. We refer to *vertex strings* 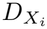 as the set of strings containing at least a *k*-mer from *X*_*i*_, and to *D*_*X*_ as the set of all vertex strings. Any string that *does not* contain a *k*-mer from *X* is referred to as an *edge string*, and *D*_*Y*_ is the union of all edge strings. If an edge string contains the character *e*_*j*_, then it is part of the edge strings 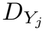. Therefore, 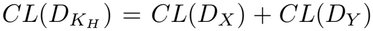. Notice that 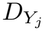 contains only edge strings. Thus, if a *k*-mer of *Y*_*j*_ is represented inside a vertex string, it is accounted for in *D*_*X*_, not in 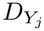.

#### Example 1.

We give an example of our reduction in Figure 1. The vertex cover consists of the single node *A*, shown in the top-left of the graph in gray. The corresponding *k*-mers are shown on the right. Solid edges represent overlaps. Dotted lines indicate possible merges between *k*-mers that differ in only one position which serve to illustrate where merging into a degenerate string is possible. The *k*-mers of the form \**v*_*i*_*v*_*i*_ form a clique under these dotted edges. Dashed boxes highlight the optimal compression for this instance, and dashed arrows show the resulting degeneratigs. In this case, node *A* is selected, forming the degenerate *k*-mer { *Ā, E, F* }*AA*. The SPDS 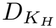 with minimum cumulative length is formed by 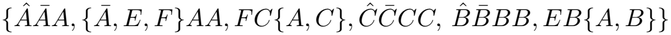, with a cumulative length 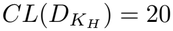.

**Fig. 1.**
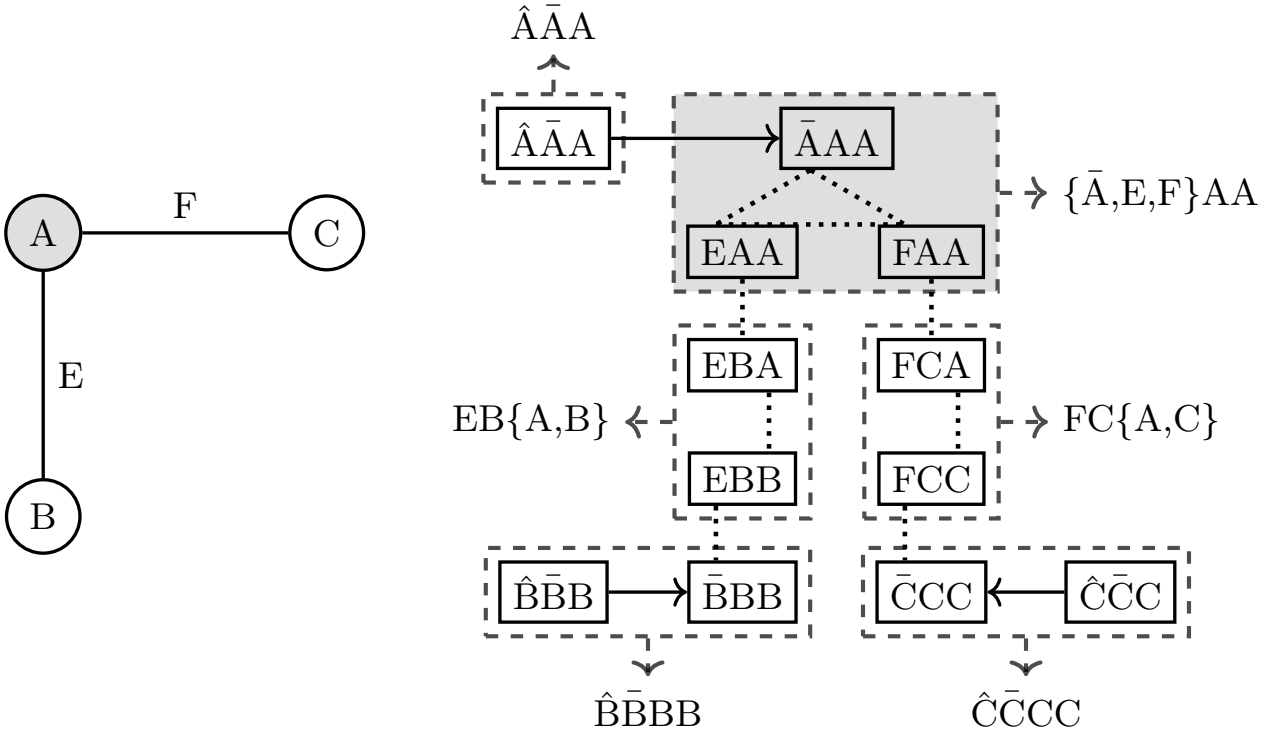
Example of our reduction for fixed *k* = 3, from a graph (left) to a set of *k*-mers (right).

#### Lemma 1.

*Let a graph H* = (*V, E*) *and a non-negative integer r be given, and let K*_*H*_ *be the set of k-mers produced by our construction, with k* ≥ 3. *Then H has a vertex cover of size at most r if and only if there exists an SPDS* 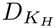 *such that* 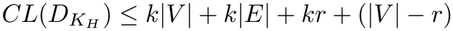.

Before giving the proof of Lemma 1 we give four key claims necessary for the proof. Their proofs can be found in Appendix A. Firstly, we can merge vertex *k*-mers when selected.

#### Claim 1.

*If a vertex v*_*i*_ *is selected, then all k-mers of the form* \**v*_*i*_*v*_*i*_ *can be merged into one degenerate k-mer without increasing the cumulative length*.

Secondly, we cannot merge all the edges in *Y*_*j*_ in a single degenerate *k*-mer.

#### Claim 2.

*For any edge e*_*j*_ = (*v*_*p*_, *v*_*q*_), *we cannot merge the three k-mers e*_*j*_*v*_*p*_*v*_*p*_, *e*_*j*_*v*_*q*_*v*_*p*_, *and e*_*j*_*v*_*q*_*v*_*q*_ *all in a single degenerate k-mer*.

Lastly, we have some lower bounds regarding how many characters are required when selecting a vertex, both for the *k*-mers in *Y* and *X*.

#### Claim 3.

*Let e*_*j*_ = (*v*_*p*_, *v*_*q*_). *If at least one of v*_*p*_ *or v*_*q*_ *is selected, then the k-mers of Y*_*j*_ *not already represented in vertex strings can be represented with k characters, and any representation needs at least k characters. If neither endpoint is selected, CL*(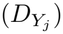) ≥ 2*k*.

#### Claim 4.

*If v*_*i*_ *is selected, then the k-mers associated with X*_*i*_ *contribute at least* 2*k characters. If v*_*i*_ *is not selected, then they contribute at least k* + 1 *characters, and this bound is attainable*.

With these claims in place we now prove Lemma 1.

*Proof*. We prove the two directions of the implication.

For the *forward* direction, assume that *H* has a vertex cover *C* with |*C*| ≤ *r*. For each selected vertex *v*_*i*_ ∈ *C*, we represent the *k*-mers associated with *X*_*i*_ using 2*k* characters: *k* characters for 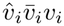, and *k* characters for the merged *k*-mers of the form \**v*_*i*_*v*_*i*_. For each non-selected vertex, we compact the two *k*-mers of *X*_*i*_ into one string of length *k* + 1 (Claim 4). Since every edge is covered by at least one selected vertex we have:

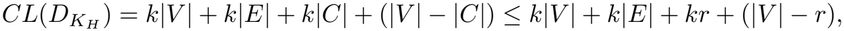

where for the last inequality we use |*C*| ≤ *r* and *k* ≥ 3.

For the *backward* direction, assume there exists 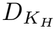 with 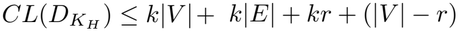. Let *S*_*D*_ be the set of selected vertices in 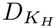 and let *u* be the number of edge gadgets for which no endpoint is selected. By Claim 4, each selected vertex contributes at least an additional *k* characters, while each non-selected vertex contributes at least 1 additional character. Lastly each edge with no selected endpoint contributes an additional *k* characters by Claim 3. Therefore 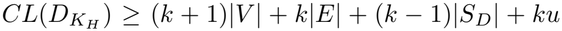. Combining the lower bound with the assumption gives

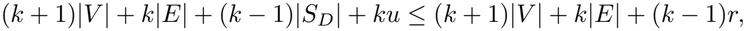

so (*k* − 1)|*S*_*D*_| + *ku* ≤ (*k* − 1)*r*. Since 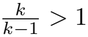 for *k* ≥ 3, we get: |*S*_*D*_| + *u* ≤ *r*.

By constructing a vertex cover *C*_*D*_ for *H* by starting with *S*_*D*_ and adding one vertex for each edge not covered in *S*_*D*_ we have: |*C*_*D*_| ≤ |*S*_*D*_| + *u* ≤ *r*. Thus *H* has a vertex cover of size at most *r*.

The generalization for *k >* 3 works as follows. The set *X*_*i*_ of *k*-mers is modified to include padding characters. Specifically, one additional copy of *v*_*i*_ is added to the first *k*-mer, and both *k*-mers are padded using a single new character *w*:

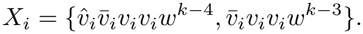

Therefore, every occurrence of \**v*_*i*_*v*_*i*_ is replaced by \**v*_*i*_*v*_*i*_*w*^*k−*3^. Each edge set *Y*_*j*_ is similarly modified:

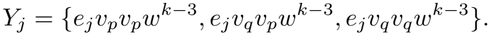

The same proof remains valid, as the added padding does not introduce any new overlaps between *k*-mers or possible merging. Any pair of *k*-mers that differed by more than one character still differs by more than one character after padding.

#### Theorem 1.

*For every fixed k* ≥ 3 *and unbounded alphabet*, Degeneratigs *is NP-hard*.

*Proof*. The claim follows from Lemma 1. The reduction runs in polynomial time: it constructs two *k*-mers for each vertex and three *k*-mers for each edge, and therefore has size O(*k*|*E*| + *k*|*V* |).

#### Theorem 2.

*For every fixed k* ≥ 3 *and unbounded alphabet*, Repeat-Free Degeneratigs *is NP-hard*.

The proof follows from two observations. First, for every yes-instance, there exists a solution with no repeating *k*-mers. Second, for every no-instance if there is no SPDS allowing repeats with cumulative length *k*|*V* | + *k*|*E*| + *kr* + (|*V* | − *r*), then there is no repeat-free SPDS satisfying that bound either. The full proof is given in Appendix A.

### 4.2 A Reduction for Fixed Alphabet Size

We now prove that Degeneratigs is NP-hard for fixed alphabet size and unbounded *k*. For unary alphabet the problem is trivial, since there is exactly one distinct *k*-mer. We first give a reduction from Minimum Vertex Cover, similar to the one given for fixed *k*, which shows that both Degeneratigs and Repeat-Free Degeneratigs are NP-hard for |*Σ*| ≥ 4 and unbounded *k*. We also give another reduction, which only works for binary alphabet and Degeneratigs but not for Repeat-Free Degeneratigs.

We reduce from Minimum Vertex Cover on 3-regular graphs, with a proper 3-edge-coloring. This problem is NP-hard, since Maximum independent set is NP-hard even on edge-3-colored 3-regular graphs, and *C* ⊆ *V* is a vertex cover if and only if *V* \ *C* is an independent set [6]. A *3-edge-colored* graph (*V, E*, col) is a graph (*V, E*) with a given *proper* coloring col : *E* → {1, 2, 3}. A coloring is *proper* if all edges adjacent to the same vertex have distinct colors. A graph is *3-regular* if every vertex has degree *exactly* 3 edges.

We set the alphabet to be *Σ* = {0, 1, 2, 3}. For each vertex *v*_*i*_, we assign a one-hot encoding: a binary string of length |*V* | containing exactly a single one in a unique position and |*V* |− 1 zeros in the other positions. We denote this encoding by enc(*v*_*i*_). For each edge *e*_*j*_ = (*v*_*p*_, *v*_*q*_), we define its encoding as the bitwise OR of the encodings of its vertices:

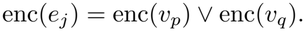

For each vertex *v*_*i*_ we create two overlapping *k*-mers, where *k* = |*V* | + 3:

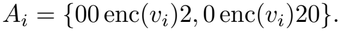

Let *A* = *A*_1_ ∪ *A*_2_ ∪ … ∪ *A*_|*V* |_. The purpose of the suffixes 2 and 20 is to prevent unintended merges with *k*-mers from other vertices. The first 0 in the string 00 enc(*v*_*i*_)2 is used to ensure overlap between the two *k*-mers. In contrast, the first 0 in 0 enc(*v*_*i*_)20 marks the string as representing a node. The symbols 1, 2, 3 encode the three edge colors, while 0 marks vertex *k*-mers.

For each edge *e*_*j*_ = (*v*_*p*_, *v*_*q*_) ∈ *E* we create three non-overlapping *k*-mers:

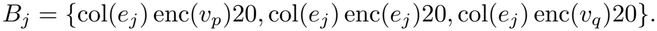

Let *B* = *B*_1_ ∪ *B*_2_ ∪ … ∪ *B*_|*E*|_, then *T*_*H*_ = *A* ∪ *B*.

#### Example 2.

We give an example of our reduction in Figure 2. The graph on the left is a subgraph of a 3-regular graph with a 3-edge-coloring. Each edge is colored light gray (1), gray (2), or black (3). We underline these characters (e.g., 1) for clarity, but they are treated as standard characters. The same applies to 0, which marks the node *k*-mers. Solid edges represent overlaps, while dotted lines indicate potential merges between *k*-mers differing in a single position. Here, the encoding enc(*v*_*i*_) has length 4 because we are visualizing only 4 nodes, though in practice it would match the number of vertices in the graph.

**Fig. 2.**
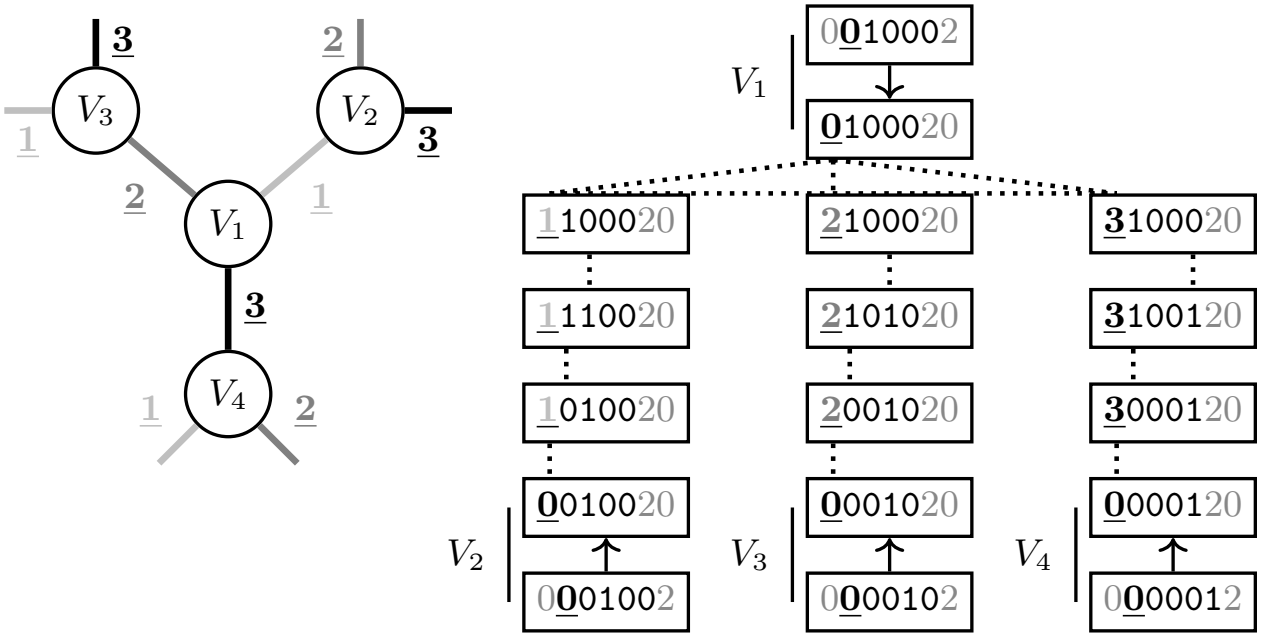
Example of our reduction for fixed |*Σ*| = 4, from a subgraph of a 3-regular 3-edge-colored graph (left) to a set of *k*-mers (right).

We say that a vertex *v*_*i*_ is *selected* if at least two distinct *k*-mers of the form * enc(*v*_*i*_)20 are merged together. Let 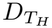 be a spectrum-preserving degenerate string set for the set of *k*-mers *T*_*H*_, constructed from a graph *H* via our reduction. We define a bipartition of the strings in 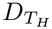 as follows. We refer to *vertex strings* 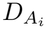 as the set of strings containing at least a *k*-mer from *A*_*i*_, and *D*_*A*_ as the set of all vertex strings. Any string that *does not* contain a *k*-mer from *A* is referred to as an *edge string*, and *D*_*B*_ is the union of all edge strings. Therefore, 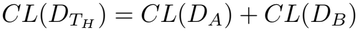.

#### Lemma 2.

*Let a 3-regular graph H* = (*V, E*), *equipped with a proper 3-edge-coloring* col *and a non-negative integer r, be given. Let T*_*H*_ *be the set of k-mers produced by our construction, with* |*Σ*| ≥ 4 *and k* = |*V* | + 3. *Then, H has a vertex cover of size at most r if and only if there exists an SPDS* 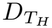 *such that* 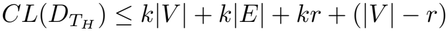.

The proof follows the same structure as the one for fixed *k*. The analogues of Claims 1, 2, 3 and 4 also hold for this reduction. The full proof is given in Appendix C.

#### Theorem 3.

*For every fixed* |*Σ*| ≥ 4 *and unbounded k*, Degeneratigs *is NP-hard*.

*Proof*. The claim follows from Lemma 2. The reduction runs in polynomial time: it constructs two *k*-mers for each vertex and three *k*-mers for each edge, and therefore has size O(*k*|*E*| + *k*|*V* |). Since *k* = |*V* | + 3, the total reduction runs in O(|*E*||*V* | + |*V* |^2^) time. For any fixed alphabet of size at least four, the same construction applies by using only four characters of the alphabet.

For Problem 3, we show that the problem is NP-hard even for binary alphabet. The theorem and proof can be found in Appendix B. This reduction starts from a different problem. Although it is much more straightforward, it does not immediately extend to Problem 4, unlike the reduction from vertex cover.

#### Theorem 4.

*For every fixed* |*Σ*| ≥ 4 *and unbounded k*, Repeat-Free Degeneratigs *is NP-hard*.

The proof is similar to the one of Theorem 2 and is given in Appendix C.

## 5 Solving Degeneratigs via Integer Linear Programming

With the hardness of both Degeneratigs and Repeat-Free Degeneratigs established, one way to obtain exact solutions for small instances in practice is to utilize *integer linear programming (ILP)*. We here present a naive formulation (Algorithm 1), which can be used to solve Degeneratigs and Repeat-Free Degeneratigs. This ILP can also be extended into a more refined solution specialized for Repeat-Free Degeneratigs, which we develop in Appendix D.

We give the full ILP for the naive formulation in Algorithm 1, which we proceed to describe here. Notably for this version, the cumulative length *CL*(*D*) of any optimal solution *D* is bounded by the input *k*-mer set *K*, that is, *CL*(*D*) ≤ *CL*(*K*) = *k*|*K*|.

Since we have an upper bound, we can encode the solution space explicitly via a series of *L* binary variables 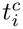 (see Domain `D.01`). Specifically, we encode a set of *m* degenerate strings *D* = {*d*^1^, *d*^2^, …, *d*^*m*^} as some concatenated degenerate string *d*^*′*^ = *s*^0^*d*^1^*s*^1^*d*^2^*s*^2^ … *d*^*m*^*s*^*m*^ over alphabet *Σ* ∪ {$} with *s*^*i*^ representing runs of the delimiter character $ ∉ *Σ*.

We then set 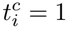 if and only if *c* ∈ *d*^*′*^[*i*]. Using the upper bound provided by *K*, we know we need at most *L* ≤ (*k* + 1)|*K*| degenerate characters for *d*^*′*^. This bound can be further tightened if a better solution is found.

The only constraint necessary to enforce this formulation is (`C.01`). This ensures that each character *d*^*′*^[*i*] is a degenerate character from *Σ, d*^*′*^[*i*] ⊆ *Σ*, or that *d*^*′*^[*i*] = {$}, but not both. It is not necessary to enforce that at least one 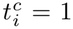 for a given *i*, this, as any such solution will be sub-optimal.

To ensure that *d*^*′*^ represents a solution to Degeneratigs, we need to enforce that (i) each *k*-mer *u* from *K* is in the spectrum of *d*^*′*^ and (ii) no *k*-mer *x* ∈ *Σ*^*k*^ \ *K* is in the spectrum of *d*^*′*^. To enforce (i), we use a variable *r*_*v,i*_ (Domain `D.02`) that signifies that *v* ∈ *K* occurs at position *i* in *d*^*′*^. We make sure that if *r*_*v,i*_ = 1, *v* is also encoded via the corresponding *t*-variables in constraint `C.02` and enforce that each occurrence of *v* in *d*^*′*^ also induces *r*_*v,i*_ to be set in `C.03`. We can then enforce that each *k*-mer occurs at least once by `C.04.A.` To enforce the repeat-free variant, we can require each *k*-mer to occur *exactly once* by `C.04.B` instead.

The only thing left to enforce is that no *k*-mer outside of *K* occurs in *d*^*′*^. The number of such *k*-mers is typically exponential. We therefore employ the following set of strings, which is of polynomial size.

### Definition 1

**(Forbidden Prefix Set)**. *The set of* forbidden prefixes 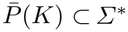 *for a k-mer set K over alphabet Σ is the maximal set of strings over Σ, such that for each* 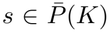, |*s*| ≤ *k and s*[1, |*s*| − 1] *is a prefix of some k-mer in K, but s is not the prefix of any k-mer in K*.

We note that 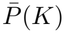 is of polynomial size, more specifically, 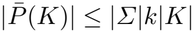. Moreover, it is enough to ensure that no forbidden prefix occurs in *d*^*′*^ as the following lemma shows.

### Lemma 3.

*Given x* ∈ *Σ*^*k*^ \ *K, there is* 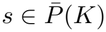, *such that s is a prefix of x*.

*Proof*. Let *v* be the *k*-mer in *K* that has the longest common prefix with *x*. Let that prefix be of length *l < k*, that is *v*[1, *l*] = *x*[1, *l*], but *v*[1, *l* + 1]≠ *x*[1, *l* + 1]. Then 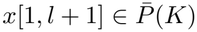.

We ensure that forbidden prefixes do not occur in *d*^*′*^ except at string ends by Constraint `C.05`. Finally, in order to minimize the cumulative length of the solution, we maximize the number of delimiter characters.

### Algorithm 1

Naive ILP solution for Degeneratigs (`C.04.A`) and Repeat-Free Degeneratigs (`C.04.B`)

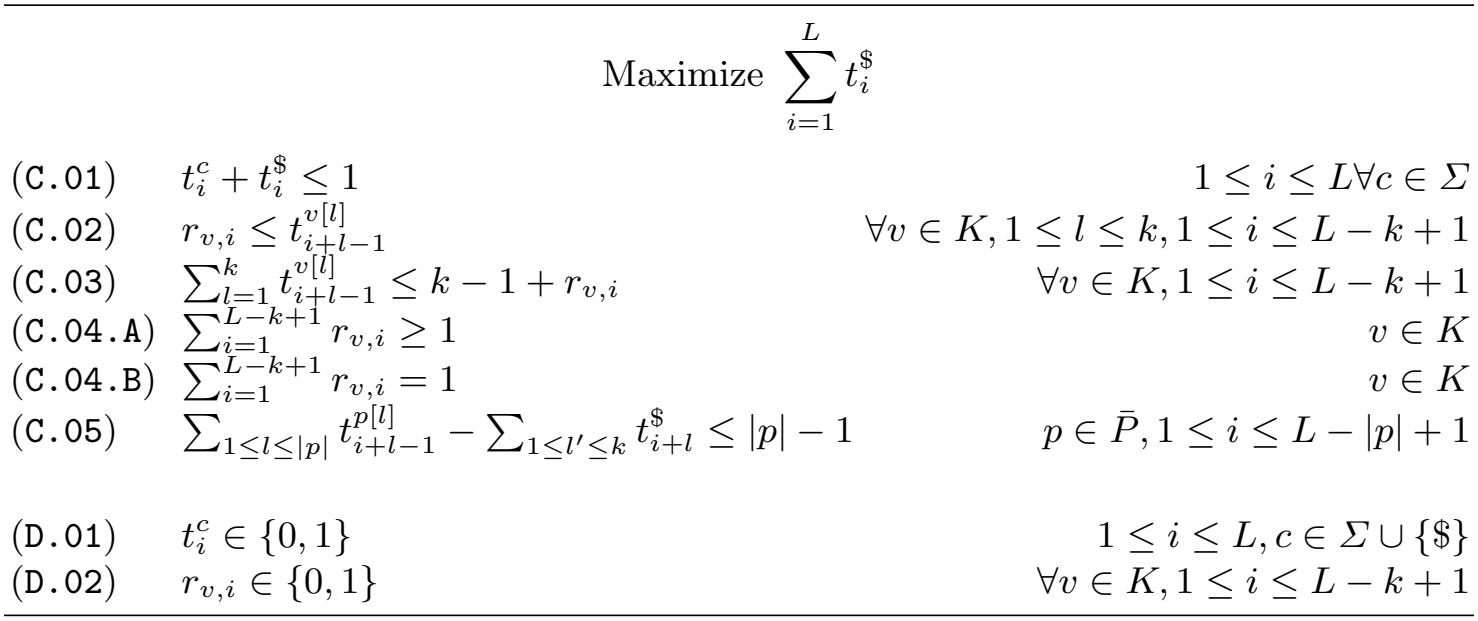

## 6 Degeneratigs of SARS-CoV-2 Genomes

To examine whether degeneratigs can offer an improvement in practice over eulertigs or matchtigs, we downloaded all 2732 currently available SARS-CoV-2 genomes that were flagged with assembly level “complete” from Genbank. As these are viral genomes, we assume the relative orientation of sequences is largely conserved. As a result, we expect *k*-mers to occur predominantly in the same orientation across genomes, making it sufficient to consider only forward *k*-mers. In the following experiment, we use *k* = 21.

For our analyses, we ignored non-ACGT characters, discarding all *k*-mers including other characters. We proceeded to subsample to 500, 1000, 1500,2000 and 2500 genomes and finally used all 2732 genomes. On each sample, we used GGCAT [7] to determine the unitigs of the 21-mers of these genomes. We then determined eulertigs [12] as well as greedy heuristic matchtigs [13] from the unitigs using GGCAT. In all cases we used the `-f` flag in GGCAT to ensure that only forward *k*-mers are used.

We applied a heuristic strategy to determine repeat-free degeneratigs. It breaks the problem into (not necessarily optimal, but compatible) subproblems, which are then solved with the repeat-free ILP. The full description of this strategy is given in Appendix D.1. Implementations for the heuristic as well as all ILPs are available at https://github.com/gi-bielefeld/degeneratigs-ilp.

The results are shown in Figure 3. In this experiment, we see that repeat-free degeneratigs consistently yield a text representation that is about 84% the size of the matchtigs representation, which is similar to the improvement size of 88% achieved by matchtigs with respect to eulertigs.

**Fig. 3.**
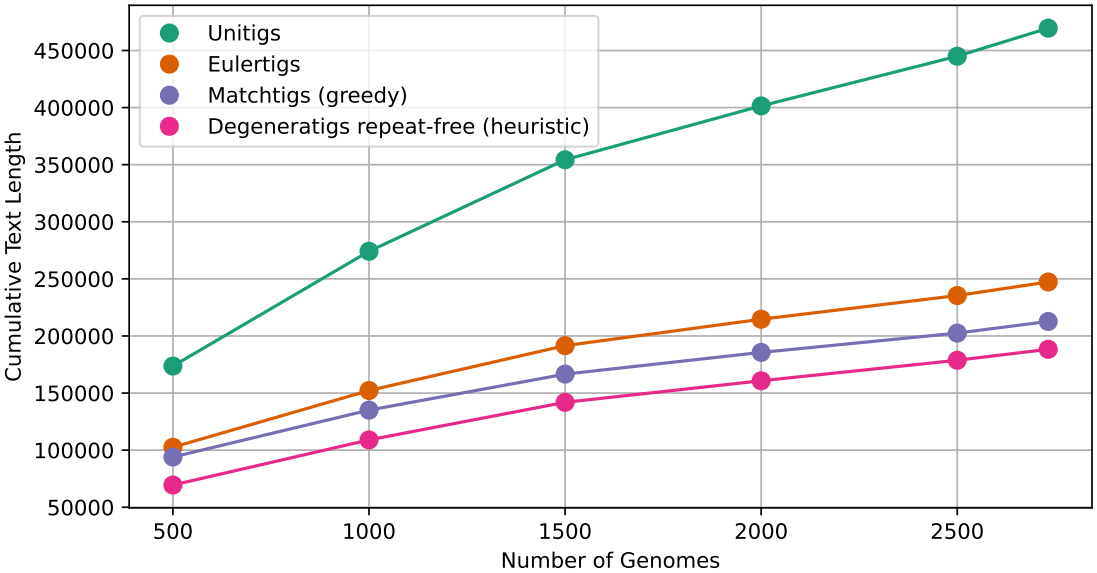
Cumulative text lengths on 500, 1000, 1500, 2000, 2500 and all 2732 SARS-CoV-2 genomes for unitigs, eulertigs, heuristically determined matchtigs and heuristically determined repeat-free degeneratigs.

However, we also note that currently the computation of eulertigs and matchtigs is much faster, each taking few seconds to compute, whereas the degeneratigs heuristic ran between 2 and 8 minutes (data not shown). This emphasizes the potential of a faster heuristic for degeneratigs, especially as on smaller subset of this datasets, the heuristic performs close to optimal as we detail in Appendix E.

## 7 Discussion

We introduced Degeneratigs, a minimum-length text representation of sets of *k*-mers using degenerate strings. Unlike the corresponding problems for ordinary strings, namely eulertigs or matchtigs, the degenerate variant is NP-hard. This holds for fixed alphabet size |*Σ*| ≥ 4 and for fixed *k* ≥ 3, both with and without repeated occurrences of *k*-mers. We also give a reduction for binary alphabet for Degeneratigs with repeated occurrences, while for |*Σ*| = 2 and |*Σ*| = 3, it remains an open question whether the variant Repeat-Free Degeneratigs is NP-hard. For *k* = 2, we believe the problem may no longer be NP-hard, although this case has limited practical relevance.

Our experiments on SARS-CoV-2 genomes indicate that degenerate representations can achieve a 16% shorter representation than matchtigs. Nonetheless, we also point out that a naive representation of degenerate strings requires |*Σ*| bits per character as opposed to ⌈log_2_ |*Σ*|⌉ bits. Thus, an efficient encoding is needed, for example using ⌈log_2_ |*Σ*|⌉ bits per character and maintaining an auxiliary data structure to indicate which positions allow multiple alternatives.

Lastly, in this work we did not account for the double-stranded nature of DNA, where *k*-mers are usually considered equivalent up to reverse complement. Future work will be focused on addressing this issue.

## Acknowledgments

We thank Roland Wittler for helpful discussions. This work was supported in part by the BMBF-funded de.NBI Cloud within the German Network for Bioinformatics Infrastructure (de.NBI) (031A532B, 031A533A, 031A533B, 031A534A, 031A535A, 031A537A,

## A Reduction Minimum Vertex Cover to Degeneratigs for *k ≥* 3

We begin by establishing four key claims.

Firstly, we show that we can merge vertex *k*-mers when selected.

### Claim 1.

*Proof*. Since *v*_*i*_ is selected in an SPDS *D*, we have at least two *k*-mers *xv*_*i*_*v*_*i*_ and *yv*_*i*_*v*_*i*_ merged together. Let *zv*_*i*_*v*_*i*_ be another *k*-mer of this form that is not merged with not merged with {*x, y*, …}*v*_*i*_*v*_*i*_. We construct an SPDS *D*^*′*^ from *D* by adding *z*, tot the first position of the degenerate *k*-mer {*x, y*, …}*v*_*i*_*v*_*i*_. This does not increase the cumulative length, and does not create any new *k*-mer. If *zv*_*i*_*v*_*i*_ in *D* was represented on its own, this operation reduces by *k* characters the cumulative length. If it appears in another degenerate *k*-mer then removing it does not change the cumulative length. Finally, if the 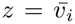, and 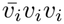 was compacted with 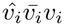, forming the string 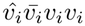, we would reduce the length by one. Repeating this argument for every missing *z* gives the claim.

Secondly, we cannot merge all the edges in *Y*_*j*_ in a single degenerate *k*-mer.

### Claim 2.

*Proof*. The only merge representing the three *k*-mers is *e*_*j*_{*v*_*p*_, *v*_*q*_}{*v*_*p*_, *v*_*q*_}, but it is not a valid merge since it creates a new *k*-mer *e*_*j*_*v*_*p*_*v*_*q*_ ∉ *K*_*H*_ .

Lastly, we prove two more claims regarding how many characters are required when selecting a vertex, both for the *k*-mers in *Y* and *X*.

### Claim 3.

*Let e*_*j*_ = (*v*_*p*_, *v*_*q*_). *If at least one of v*_*p*_ *or v*_*q*_ *is selected, then the k-mers of Y*_*j*_ *not already represented in vertex strings can be represented with k characters, and any representation needs at least k characters. If neither endpoint is selected, CL*(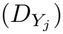 ) ≥ 2*k*.

*Proof*. If both vertices are selected then *k* characters are necessary and sufficient to represent the *k*-mer *e*_*j*_*v*_*q*_*v*_*p*_. If exactly one vertex is selected, say *v*_*p*_, the remaining edge *k*-mers *e*_*j*_*v*_*q*_*v*_*p*_ and *e*_*j*_*v*_*q*_*v*_*q*_, can be merged into one degenerate *k*-mers, which is also *k* characters in total. If neither vertex is selected, note that the three edge *k*-mers cannot be compacted by overlaps with other *k*-mers by construction. Together If neither vertex is selected, then by Claim 2, we need 2*k* characters to represent the three *k*-mers of the edge: either {*e*_*j*_{*v*_*p*_, *v*_*q*_}*v*_*p*_, *e*_*j*_*v*_*q*_*v*_*q*_} or {*e*_*j*_*v*_*q*_{*v*_*p*_, *v*_*q*_}, *e*_*j*_*v*_*p*_*v*_*p*_}.

### Claim 4.

*Proof*. Since there are two *k*-mers per vertex, they can be represented separately using 2*k* characters or compacted into one string of length *k* + 1. If vertex *v*_*i*_ is selected, then by Claim 1, we can merge all *k*-mers of the form \**v*_*i*_*v*_*i*_ into a single degenerate *k*-mer, which contributes *k* characters. Additionally, the *k*-mer 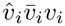 must be represented separately from the degenerate *k*-mer \**v*_*i*_*v*_*i*_, since the first two symbol are incompatible: the former starts with 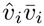 while the latter does not start with 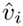 and proceeds with *v*_*i*_. They also cannot be compacted by an overlap. The only possible overlap of 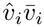 is with 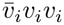 however, after *v*_*i*_ is selected, the degenerate *k*-mer \**v*_*i*_*v*_*i*_ contains at least one first symbol different from 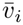. Such an overlap would therefore induce a *k*-mer outside *K*_*H*_ . Hence 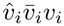 requires an extra *k* characters, for a total of 2*k*.

If *v*_*i*_ is not selected, we cannot merge the two vertex *k*-mers of *X*_*i*_ since they differ in more than one position, but we can compact them into a single string, which requires *k* + 1 characters.

### Theorem 2.

*For every fixed k* ≥ 3 *and unbounded alphabet*, Repeat-Free Degeneratigs *is NP-hard*.

*Proof*. We use the same polynomial-time reduction as in Lemma 1. For every yes-instance of vertex cover, the SPDS constructed from it is repeat-free: every *k*-mer of *K*_*H*_ is assigned either to a vertex string or to an edge string, and no *k*-mer is represented in both. Since distinct gadgets use distinct symbols, no *k*-mer is induced by two different windows. Hence a yes-instance of vertex cover gives a repeat-free SPDS of the same cumulative length.

Conversely, for every no-instance, we know that every repeat-free SPDS is also an SPDS. Therefore, if no SPDS exists with cumulative length at most *k*|*V* | + *k*|*E*| + *kr* + (|*V* | − *r*), then no repeat-free SPDS of cumulative length at most this bound exists either.

## B Reduction Minimum Disjunctive Normal Form to Degeneratigs for |*Σ*| *≥* 2

We now prove NP-hardness for the binary alphabet *Σ* = {0, 1} but only for Problem 3. We reduce from Minimum Disjunctive Normal Form, defined as (Min-dnf(a)) in [1]. An instance consists of a set *A* ⊆ {0, 1}^*n*^ and an integer *r*. A *term*, or *cube*, is an element *c* ∈ {0, 1, *}^*n*^, where * denotes a do not care position. A cube *c contains x* ∈ {0, 1}^*n*^ if *x*_*i*_ = *c*_*i*_ for every position *i* with *c*_*i*_≠ *. A set of cubes *C* represents *A* if the union of the strings contained in its cubes is exactly *A*. The problem asks whether there are at most *r* cubes whose union is exactly *A*.

The reduction works as follows. Let *k* = *n* + 2. We construct a set of binary *k*-mers as:

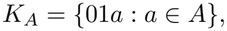

and set the length bound to *kr*. The prefix 01 prevents compaction: every length-(*k* − 1) suffix of a *k*-mer in *K*_*A*_ starts with 1, whereas every length-(*k* − 1) prefix starts with 0. Hence no two *k*-mers in *K*_*A*_ overlap by *k* − 1 characters. In this case the Degeneratigs is reduced to minimizing the number of degenerate *k*-mers.

### Lemma 4.

*Let A* ⊆ {0, 1}^*n*^, *let r be a positive integer, and let K*_*A*_ *be the set of k-mers produced by our construction. Then A can be represented by at most r cubes if and only if there exists an SPDS* 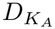 *such that CL*(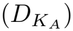) ≤ *kr*.

*Proof*. Assume *A* can be represented with at most *r* cubes: *c*_1_, …, *c*_*t*_, *t* ≤ *r*. We can take each of these cubes and construct a *k*-mer by prepending 01. So 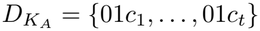. Since the cubes contain exclusively values from *A*, 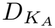 induces exactly *A*, with *CL*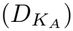 = *kt* ≤ *kr*.

Given an SPDS 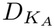 with *CL*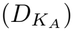 ≤ *kr*, we can assume that each 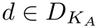 has |*d*| = *k*, since a compaction would create at least a *k*-mer not in *K*_*A*_, and every string smaller than *k* cannot induce a *k*-mer. Moreover, each *d* has the form 01*c*, where *c* ∈ {0, 1, *}^*n*^. Then we can take from each *d* the suffix *c* which forms a set of at most *r* cubes. Because 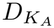 is an SPDS for *K*_*A*_, every *a* ∈ *A* is contained in at least one cube. Also, since 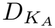 induces no *k*-mer outside *K*_*A*_, no cube contains a string outside *A*.

From this, the NP-hardness follows.

### Theorem 5.

*For every fixed alphabet size* |*Σ*| ≥ 2 *and unbounded k*, Degeneratigs *is NP-hard*.

*Proof*. The claim follows from Lemma 4 and from the fact that the construction is polynomial-time. The lemma proves NP-hardness over the binary alphabet. For any fixed alphabet of size at least two, the same construction applies by using only two characters of the alphabet.

This proof is stronger than what we proved for fixed *k* and for |*Σ*| ≥ 4, because it shows that minimizing the number of degenerate *k*-mers, i.e., degenerate strings of length *k*, is already NP-hard, even without considering compacting overlapping *k*-mers.

## C Reduction Minimum Vertex Cover to Degeneratigs for |*Σ*| *≥* 4

Here we give the full proof of Lemma 2. We first restate the Lemma:

### Lemma 2.

*Let a 3-regular graph H* = (*V, E*), *equipped with a proper 3-edge-coloring* col *and a non-negative integer r, be given. Let T*_*H*_ *be the set of k-mers produced by our construction, with* |*Σ*| ≥ 4 *and k* = |*V* | + 3. *Then, H has a vertex cover of size at most r if and only if there exists an SPDS* 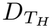 *such that CL*(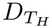) ≤ *k*|*V* | + *k*|*E*| + *kr* + (|*V* | − *r*).

We begin by establishing four key claims.

### Claim 5.

*If a vertex v*_*i*_ *is selected, then all k-mers of the form* * enc(*v*_*i*_)20 *can be merged into one degenerate k-mer without increasing the cumulative length*.

*Proof*. Since *v*_*i*_ is selected in an SPDS *D*, we have at least two *k*-mers *x* enc(*v*_*i*_)20 and *y* enc(*v*_*i*_)20 merged together. Let *z* enc(*v*_*i*_)20 be another *k*-mer of this form that is not merged with not merged with {*x, y*, …} enc(*v*_*i*_)20. We construct an SPDS *D*^*′*^ from *D* by adding *z*, tot the first position of the degenerate *k*-mer {*x, y*, …} enc(*v*_*i*_)20. This does not increase the cumulative length, and does not create any new *k*-mer. If *z* enc(*v*_*i*_)20 in *D* was represented on its own, this operation reduces by *k* characters the cumulative length. If it appears in another degenerate *k*-mer then removing it does not change the cumulative length. Finally, if the *z* = 0, and 0 enc(*v*_*i*_)20 was compacted with 00 enc(*v*_*i*_)2, forming the string 00 enc(*v*_*i*_)20, we would reduce the length by one. Repeating this argument for every missing *z* gives the claim.

### Claim 6.

*For each edge e*_*j*_ = (*v*_*p*_, *v*_*q*_), *we cannot merge the three k-mers* col(*e*_*j*_) enc(*v*_*p*_)20, col(*e*_*j*_) enc(*e*_*j*_)20, *and* col(*e*_*j*_) enc(*v*_*q*_)20 *all in a single degenerate k-mer*.

*Proof*. The only merge representing the three *k*-mers is of the form col(*e*_*j*_)0^*^{0, 1}0^*^{0, 1}0^*^20, with the set {0, 1} at the positions of the encoding of *v*_*p*_ and *v*_*q*_. This is not a valid merge since it creates a new *k*-mer col(*e*_*j*_)0^|*V* |^20 ∉ *T*_*H*_ .

Lastly, we prove two more claims regarding how many characters are required when selecting a vertex, both for the *k*-mers in *B* and *A*.

### Claim 7.

*Let e*_*j*_ = (*v*_*p*_, *v*_*q*_). *If at least one of v*_*p*_ *or v*_*q*_ *is selected, then the k-mers of B*_*j*_ *not already represented in vertex strings can be represented with k characters, and any representation needs at least k characters. If neither endpoint is selected, CL*(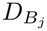) ≥ 2*k*.

*Proof*. If both vertices are selected then *k* characters are necessary and sufficient to represent the *k*-mer col(*e*_*j*_) enc(*e*_*j*_)20. If exactly one vertex is selected, say *v*_*p*_, the remaining edge *k*-mers col(*e*_*j*_) enc(*v*_*q*_)20 and col(*e*_*j*_) enc(*e*_*j*_)20, can be merged into one degenerate *k*-mer, since they differ in exactly one bit, which also results in *k* characters. If neither vertex is selected, note that the three *k*-mers of the edge cannot be compacted by overlaps with other *k*-mers by construction. Together with Claim 6, we need to represent the three *k*-mers of the edge using at least two degenerate *k*-mers, which is at least 2*k* characters. This can be done either by merging col(*e*_*j*_) enc(*v*_*p*_)20 with col(*e*_*j*_) enc(*e*_*j*_)20 and leaving col(*e*_*j*_) enc(*v*_*q*_)20 separate, or by merging col(*e*_*j*_) enc(*e*_*j*_)20 with col(*e*_*j*_) enc(*v*_*q*_)20, and leaving col(*e*_*j*_) enc(*v*_*p*_)20 separate.

### Claim 8.

*If v*_*i*_ *is selected, then the k-mers associated with A*_*i*_ *contribute at least* 2*k characters. If v*_*i*_ *is not selected, then they contribute at least k* + 1 *characters, and this bound is attainable*.

*Proof*. Since there are two *k*-mers per vertex, they can be represented separately using 2*k* characters or compacted into one string of length *k* + 1. If vertex *v*_*i*_ is selected, then by Claim 5, we can merge all *k*-mers of the form * enc(*v*_*i*_)20 into a single degenerate *k*-mer, which contributes *k* characters. Additionally, the *k*-mer 00 enc(*v*_*i*_)2 must be represented separately from the degenerate *k*-mer * enc(*v*_*i*_)20, since their last two symbols are incompatible: the former ends in either 02 or 12, whereas the latter ends in 20. Therefore, they cannot be merged into a single degenerate *k*-mer. They also cannot be compacted by an overlap. The only possible overlap of 00 enc(*v*_*i*_)2 is with 0 enc(*v*_*i*_)20; however, after *v*_*i*_ is selected, the degenerate *k*-mer * enc(*v*_*i*_)20 contains at least one first symbol different from 0. Such an overlap would therefore induce a *k*-mer outside *T*_*H*_ . Hence 00 enc(*v*_*i*_)2 requires an extra *k* characters, for a total of 2*k*.

If *v*_*i*_ is not selected, we cannot merge the two vertex *k*-mers of *A*_*i*_ since they differ in more than one position, but we can compact them into a single string, which requires *k* + 1 characters.

We now prove Lemma 2.

*Proof*. We now prove the two directions of the implication.

For the *forward* direction, assume that *H* has a vertex cover *C* with |*C*| ≤ *r*. For each selected vertex *v*_*i*_ ∈ *C*, we represent the *k*-mers associated with *A*_*i*_ using 2*k* characters: *k* characters for 00 enc(*v*_*i*_)2, and *k* characters for the merged *k*-mers of the form * enc(*v*_*i*_)20. For each non-selected vertex, we compact the two *k*-mers of *A*_*i*_ into one string of length *k* + 1 (Claim 8). Since every edge is covered by at least one selected vertex we have:

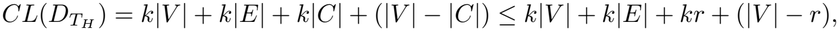

where for the last inequality we use |*C*| ≤ *r* and *k* ≥ 3, since *k* = |*V* | + 3.

For the *backward* direction, Assume there exists 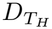 with *CL*(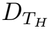 ) ≤ *k*|*V* | + *k*|*E*| + *kr* + (|*V* | − *r*). Let *S*_*D*_ be the set of selected vertices in 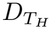 and let *u* be the number of edge gadgets for which no endpoint is selected. By Claim 8 each selected vertex contributes at least an additional *k* characters, while each non-selected vertex contributes at least 1 additional character. Lastly each edge with no selected endpoint contributes an additional *k* characters by Claim 7. Therefore

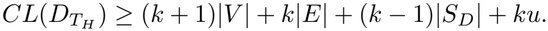

Combining the lower bound with the assumption gives

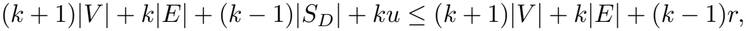

so (*k* −1)|*S*_*D*_|+*ku* ≤ (*k* −1)*r*. Since *k > k* −1 (because *k* ≥ 3), (*k* −1) (|*S*_*D*_| + *u*) ≤ (*k* − 1)*r*, and therefore we get: |*S*_*D*_| + *u* ≤ *r*.

By constructing a vertex cover *C*_*D*_ for *H* by starting with *S*_*D*_ and adding one vertex for each edge not covered in *S*_*D*_ we have:

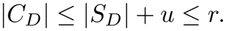

Thus *H* has a vertex cover of size at most *r*.

### Theorem 4.

*For every fixed* |*Σ*| ≥ 4 *and unbounded k*, Repeat-Free Degeneratigs *is NP-hard*.

*Proof*. We use the same polynomial-time reduction as in Lemma 2. In the forward direction, let *C* be a vertex cover of size at most *r*. Whenever a vertex *v*_*i*_ ∈ *C* is selected, we represent all *k*-mers of the form * enc(*v*_*i*_)20 by one degenerate *k*-mer. Since the graph is simple, 3-regular, and properly 3-edge-colored, these are exactly the vertex *k*-mer of *v*_*i*_ and the three *k*-mers incident to *v*_*i*_ representing the edges.

Each remaining edge gadget then represents only the *k*-mers not already represented by selected vertex strings. No *k*-mer is induced twice: the only merges used in the construction are the selected vertex of the form * enc(*v*_*i*_)20 and the merge of the edge gadget on the side of non-selected vertices, and the edge strings are chosen to contain only *k*-mers not already induced by these vertex strings. Hence the constructed SPDS is repeat-free.

The reverse direction follows because every repeat-free SPDS is also an SPDS. Thus Lemma 2 gives the same reduction for Repeat-Free Degeneratigs. For larger alphabets, the construction uses only four characters.

## D ILP Specialization for Repeat-Free Degeneratigs

In the repeat-free setting we can use the fact that each *k*-mer is only permitted to occur once. A useful concept for this formulation is the notion of a *representative*.

### Definition 2

**(Representative)**. *Given degenerate string d* = *d*_1_ … *d*_*n*_ *over alphabet Σ and some total order <, we define the* representative *r*(*d*) *of d where r*(*d*) := *r*_1_ … *r*_*n*_ *where r*_*i*_ := min *d*_*i*_ *for* 1 ≤ *i* ≤ *n*.

Notably, determining the representative and determining substrings is commutative.

### Observation 1

*Given a degenerate string d, then r*(*d*)[*i, j*] = *r*(*d*[*i, j*]) *for* 1 ≤ *i < j* ≤ |*d*|.

Since each *k*-mer in Repeat-Free Degeneratigs occurs only once, we can determine the representative of the solution string and keep track of degenerate positions only on the level of *k*-mers.

We again use a binary variable 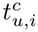 (Domain `D.01`) which encodes whether the degenerate *k*-mer *u* has character *c* at position *i*. We then use binary variable *R*_*u*_ (Domain `D.02`) to determine whether *u* is a representative (*R*_*u*_ = 1) or not (*R*_*u*_ = 0). We enforce the definition of a representative by `C.02` and `C.03`.

To encode the string, we allow to connect two representative *k*-mers *u, v* ∈ *K*, which overlap with *k* − 1 characters, i.e. *u*[2 : *k*] = *v*[1 : *k* − 1]. We encode whether we connect two representatives *u, v* by variable *x*_*u,v*_ (Domain `D.05`).

If two representatives are connected, we must enforce that the degenerate substrings in their overlap are synchronized. This is achieved by Constraint `C.04`. To complete the setup, we require each representative *u* to be connected to exactly one predecessor and one successor or otherwise flag them as string starts (*s*_*u*_ = 1) or as string ends (*e*_*u*_ = 1). This is enforced in Constraints `C.05` and `C.06`.

It remains to be ensured that all *k*-mers from *K* are represented and that no *k*-mer outside of *K* is represented. The following lemma is useful to that end.

### Lemma 5.

*Given a degenerate k-mer d* = *d*_1_ … *d*_*k*_ *with d*_*i*_ ⊆ *Σ and its representative r*(*d*). *For any k-mer v* ∈ *Σ*^*k*^ *that is induced by d, v* ∈ *ϕ*(*d*), *there is a series of k-mers r*_1_, *r*_2_, … *r*_*m*_, *such that each r*_*i*_ ∈ *ϕ*(*d*) *and r*_1_ = *r*(*d*), *r*_*m*_ = *v, such that r*_*i*_ *and r*_*i*+1_ *differ by only one position for each* 1 ≤ *i < m, that is, there is some* 1 ≤ *j* ≤ *k, such that r*_*i*_[1, *j* − 1] = *r*_*i*+1_[1, *j* − 1], *r*_*i*_[*j* + 1, *k*] = *r*_*i*+1_[*j* + 1, *k*] *and r*_*i*_≠ *r*_*i*+1_

*Proof*. The proof is constructive and builds the sequence inductively based on the different positions in *r*_*i*_ and *v*. As long as *r*_*i*_ and *v* differ with shared (possibly empty) prefix *r*_*i*_[1, *j* − 1] = *v*[1, *j* − 1], but *r*_*i*_[*j*]≠ *v*[*j*], then set *r*_*i*+1_ = *v*[1, *j*]*r*_*i*_[*j* + 1, *k*].

To keep track of where a *k*-mer is represented, we use the following graph structure.

### Definition 3.

*Given a set of k-mers K, the* grid graph *G ℛ* (*K*) *of K is an undirected graph* (*V* (*G ℛ* (*K*), *E*(*G ℛ* (*K*)), *such that V* (*G ℛ* (*K*)) = *K and* {*u, v*} ∈ *E*(*G ℛ* (*K*)) *if and only if u*≠ *v, u*[1, *i* − 1] = *v*[1, *i* − 1] *and u*[*i* + 1, *k*] = *v*[*i* + 1, *k*] *for some* 1 ≤ *i* ≤ *k*.

Lemma 5 implies that each representative is in the same component of the grid graph as the *k*-mers it represents. We can then build degenerate *k*-mers by taking subcomponents of the grid graph. To that end, we introduce a variable *r*_*u,v*_ (Domain `D.06`), which indicates whether *k*-mers *u, v* ∈ *K*, which are adjacent in the grid graph are represented by the same representative. We force *r*_*u,v*_ = 1 to be set if *u* is induced by the degenerate *k*-mer of *v* and vice versa (Constraint `C.07`) and make sure the degenerate *k*-mers of both are the same if *r*_*u,v*_ = 1 (Constraint `C.08`).

Now each *k*-mer *u* in a connected component of *G*^*′*^ = (*V, E*) where *V* = *K* and *E* = {{*u, v*} ∈ *E*(*G ℛ* (*K*) | *r*_*u,v*_ = 1} encodes the same degenerate string with 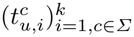. Due to Lemma 5, for any *k*-mer *x* ∈ *Σ*^*k*^ \ *K* that is encoded by the representative *v* ∈ *K*, has a sequence of *k*-mers *v* = *r*_1_, … *r*_*m*_ = *v* which are on a path in the grid graph over all *k*-mers *G ℛ* (*Σ*^*k*^). Moreover, there is some pair *r*_*i*_, *r*_*i*+1_, for which *r*_*i*_ ∉ *K* and *r*_*i*+1_ ∈ *K*. Therefore, it suffices to forbid any direct neighbors in *G ℛ* (*Σ*^*k*^) to be induced by the degenerate *k*-mer of the component (Constraint `C.09`).

We are then left to determine the total length of the solution string set. In principle, any degenerate *k*-mer adds exactly one character to the string except for the *k*-mer with which a string starts (*s*_*u*_ = 1), which adds *k*. This yields our minimization function. However, without additional constraints, this ILP does not enforce for a string to have a start, i.e. it is still possible for circular structures to arise. To that end, we keep track of the length of the prefix before *k*-mer *u* with general integer variable *l*_*u*_ (Domain `D.07`). We set this length to 0 for the string start (Constraint `C.10`) and force it to be increased for every successor (Constraint `C.11`). This way, circular structures are rendered impossible as there would have to be a point in the cycle where *l*_*u*_ decreases again.

### D.1 Heuristic Strategy

Note that Lemma 5 implies that only two *k*-mers *u, v* ∈ *K* that are in the same component in the grid graph *G ℛ* (*K*), can be part of the same degenerate *k*-mer. Moreover, two representative *k*-mers *u, v* ∈ *K* can only occur directly adjacent in a string if they share a *k* − 1 overlap, *u*[2, *k*] = *v*[1, *k* − 1]. If we consider the graph that unifies these connections, *G*^*′′*^ = (*V, E*) where *V* = *K* and *E* = *E*(*G ℛ* (*K*)) ∪ {{*u, v*} | *u, v* ∈ *K, u*[2, *k*] = *v*[1, *k* − 1]}, it is clear that the problem for each connected component in *G*^*′′*^ can be solved independently. However, in many datasets *G*^*′′*^ will only consist of one connected component. We therefore aim to fragment it by removing some *k*-mers.

#### Algorithm 2

Graph based ILP solution for Repeat-Free Degeneratigs

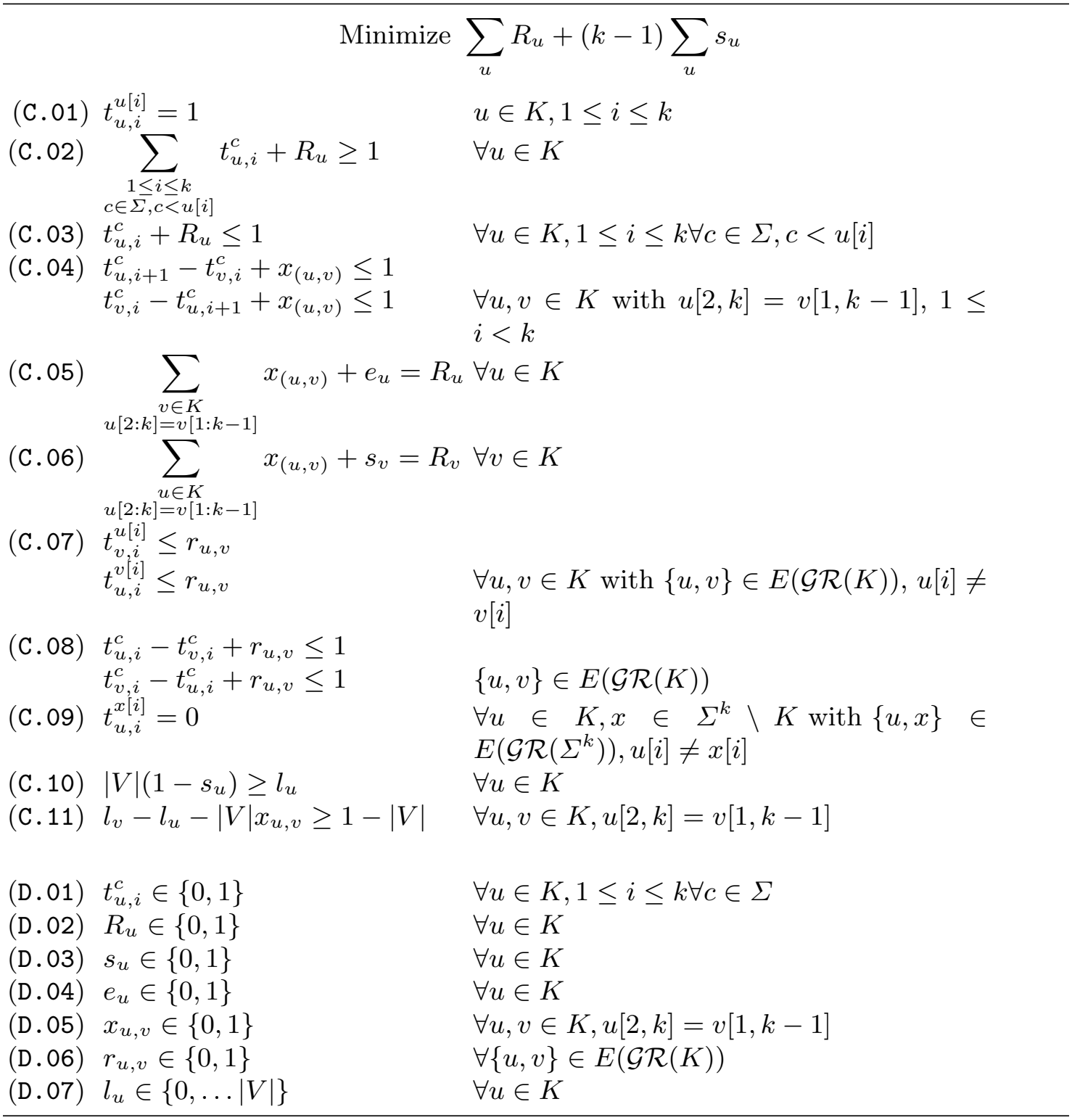

Notably if a *k*-mer *u* ∈ *K* has no neighbors in the grid graph, it will not be part of a degenerate *k*-mer. If *u* also has a unique predecessor *v* ∈ *K* with *v*[2, *k*] = *u*[1, *k* − 1] and a unique successor *w* ∈ *K* with *u*[2, *k*] = *w*[1, *k* − 1] which also have no neighbors in *G ℛ* (*K*), then there is no *u*^*′*^ ∈ *K* with *u*^*′*^≠ *u* where *v*[2, *k*] = *u*^*′*^[1, *k* − 1] or *u*^*′*^[2, *k*] = *w*[1, *k* − 1].

Therefore, if we then determine a solution *D*^*′*^ on *K*\{*u*}, *v* and *w* will occur only at the start and end of a degenerate string respectively, that is there are *sv*_*d*_, *w*_*d*_*t* ∈ *S*^*′*^ where *v*_*d*_ = {*v*[1]} … {*v*[*k*]} and *w*_*d*_ = {*w*[1]} … {*w*[*k*]}. If *sv*_*d*_≠ *w*_*d*_*t*, we can replace them by *S* = *S*^*′*^ \{*sv*_*d*_, *w*_*d*_*t*} ∪{*sv*_*d*_*w*_*d*_[*k* − 1, *k*]*t*} to obtain a solution *S* that contains *u*. If *sv*_*d*_ = *w*_*d*_*t*, we can add *u* by inserting *S* = *S*^*′*^ \ {*sv*_*d*_} ∪ {*sv*_*d*_{*u*[*k*]}}. Our heuristic consists of removing all such *k*-mers, solving the resulting subgraphs independently using Algorithm 2 and then later merging strings as described above.

## E Further Experiments on SARS-CoV-2 Genomes

To examine the quality of the heuristic strategy, we solved exact instances on 100, 200, 300, 400 and 500 genomes subsampled from all 2732 available complete SARS-CoV-2 genomes. We proceeded as before, with *k* = 21, determining Unitigs, Eulertigs, greedy Matchtigs and heuristically computed repeat-free degeneratigs.

We also ran both ILPs described in Section 5 using gurobi v9.1 with a time limit of 5 minutes to determine Degeneratigs and Repeat-Free Degeneratigs.

GGCAT computed Unitigs, Eulertigs and Matchtigs within a few seconds each. The naive Degeneratigs ILP ran out of memory (*>* 32GB) on all samples. However, the Repeat-Free ILP terminated within the time limit, yielding exact results for 100, 200 and 300 genomes and approximate results for 400 and 500 genomes after reaching the time limit.

We show the cumulative text length of all samples in Figure 4. We see that Repeat-free Degeneratigs are able to improve upon the text size consistently with respect to Unitigs, Eulertigs and Matchtigs.

**Fig. 4.**
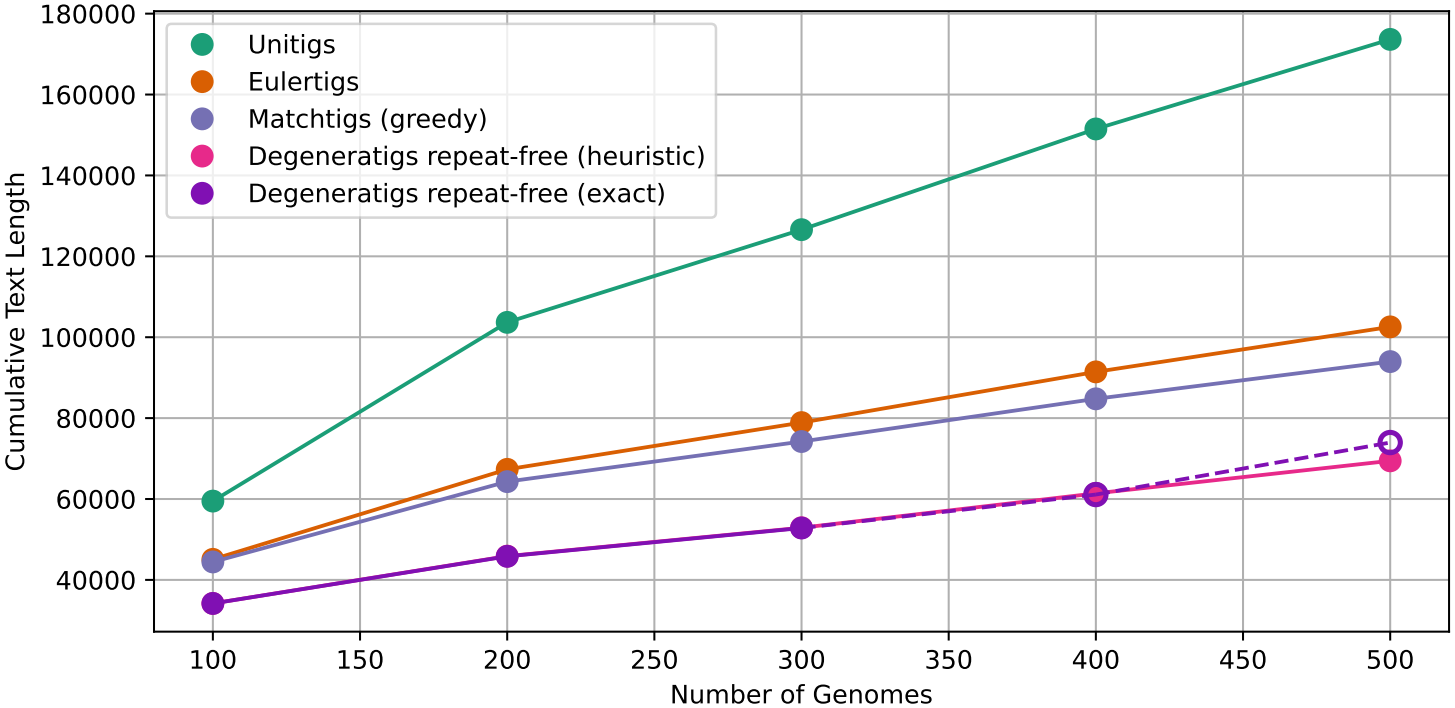
Cumulative text lengths on 100, 200, 300, 400 and 500 SARS-CoV-2 genomes for Unitigs, Eulertigs, heuristically determined Matchtigs, heuristically determined repeat-free Degeneratigs and exactly determined repeat-free Degeneratigs. Dashed lines and hollow circles indicate that the corresponding ILP instance was not solved exactly.

We also see that the difference between the heuristic and the exact ILP solution is small. In the last sample (500 genomes), the heuristic even produces a better solution than the exact ILP. This is due to the fact that the ILP was not solved to optimality in this case.

## References

1. Allender, E., Hellerstein, L., McCabe, P., Pitassi, T., Saks, M.: Minimizing disjunctive normal form formulas and ac^0^ circuits given a truth table. SIAM Journal on Computing 38(1), 63–84 (Jan 2008). 10.1137/060664537

2. Alzamel, M., Ayad, L.A.K., Bernardini, G., Grossi, R., Iliopoulos, C.S., Pisanti, N., Pissis, S.P., Rosone, G.: Comparing degenerate strings. Fundamenta Informaticae 175(1-4), 41–58 (2020). 10.3233/fi-2020-1947

3. Ascone, R., Bernardini, G., Conte, A., Equi, M., Gabory, E., Grossi, R., Pisanti, N.: A Unifying Taxonomy of Pattern Matching in Degenerate Strings and Founder Graphs. In: Pissis, S.P., Sung, W.K. (eds.) 24th International Workshop on Algorithms in Bioinformatics (WABI 2024). Leibniz International Proceedings in Informatics (LIPIcs), vol. 312, pp. 14:1–14:21. Schloss Dagstuhl – Leibniz-Zentrum für Informatik, Dagstuhl, Germany (2024). 10.4230/LIPIcs.WABI.2024.14

4. Bankevich, A., Nurk, S., Antipov, D., Gurevich, A.A., Dvorkin, M., Kulikov, A.S., Lesin, V.M., Nikolenko, S.I., Pham, S., Prjibelski, A.D., Pyshkin, A.V., Sirotkin, A.V., Vyahhi, N., Tesler, G., Alekseyev, M.A., Pevzner, P.A.: Spades: A new genome assembly algorithm and its applications to single-cell sequencing. Journal of Computational Biology 19(5), 455–477 (2012). 10.1089/cmb.2012.0021, http://dx.doi.org/10.1089/cmb.2012.0021

5. Břinda, K., Baym, M., Kucherov, G.: Simplitigs as an efficient and scalable representation of de bruijn graphs. Genome Biology 22(1) (2021). 10.1186/s13059-021-02297-z, http://dx.doi.org/10.1186/s13059-021-02297-z

6. Chlebík, M., Chlebíková, J.: Approximation Hardness for Small Occurrence Instances of NP-Hard Problems, p. 152–164. Springer Berlin Heidelberg (2003). 10.1007/3-540-44849-7_21

7. Cracco, A., Tomescu, A.I.: Extremely fast construction and querying of compacted and colored de bruijn graphs with ggcat. Genome Research (2023). 10.1101/gr.277615.122, http://dx.doi.org/10.1101/gr.277615.122

8. Lemane, T., Medvedev, P., Chikhi, R., Peterlongo, P.: kmtricks: efficient and flexible construction of bloom filters for large sequencing data collections. Bioinformatics Advances 2(1) (2022). 10.1093/bioadv/vbac029, http://dx.doi.org/10.1093/bioadv/vbac029

9. Liu, Y., Schröder, J., Schmidt, B.: Musket: a multistage k-mer spectrum-based error corrector for illumina sequence data. Bioinformatics 29(3), 308–315 (2013). 10.1093/bioinformatics/bts690, https://doi.org/10.1093/bioinformatics/bts690

10. Ondov, B.D., Treangen, T.J., Melsted, P., Mallonee, A.B., Bergman, N.H., Koren, S., Phillippy, A.M.: Mash: fast genome and metagenome distance estimation using minhash. Genome Biology 17(1) (2016). 10.1186/s13059-016-0997-x, http://dx.doi.org/10.1186/s13059-016-0997-x

11. Rahman, A., Medevedev, P.: Representation of k-mer sets using spectrumpreserving string sets. Journal of Computational Biology 28(4), 381–394 (2021). 10.1089/cmb.2020.0431, http://dx.doi.org/10.1089/cmb.2020.0431

12. Schmidt, S., Alanko, J.N.: Eulertigs: minimum plain text representation of k-mer sets without repetitions in linear time. Algorithms for Molecular Biology 18(1) (2023). 10.1186/s13015-023-00227-1

13. Schmidt, S., Khan, S., Alanko, J.N., Pibiri, G.E., Tomescu, A.I.: Matchtigs: minimum plain text representation of k-mer sets. Genome Biology 24(1) (2023). 10.1186/s13059-023-02968-z

14. Sladký, O., Veselý, P., Břinda, K.: Function-assigned masked superstrings as a versatile and compact data type for k-mer sets. bioRxiv (2024). 10.1101/2024.03.06.583483, https://www.biorxiv.org/content/early/2024/03/11/2024.03.06.583483

15. Wood, D.E., Salzberg, S.L.: Kraken: ultrafast metagenomic sequence classification using exact alignments. Genome Biology 15(3) (2014). 10.1186/gb-2014-15-3-r46, http://dx.doi.org/10.1186/gb-2014-15-3-r46

